# Viral-bacterial arms race in the marine sponge *Halichondria panicea*

**DOI:** 10.64898/2026.11.26.769407

**Authors:** Wenqing Shi, David K. Ngugi, Ute Hentschel

**Affiliations:** Research Unit Marine Symbioses, GEOMAR Helmholtz Centre for Ocean Research Kiel, Wischhofstraße 1-3, 24148 Kiel, Germany; Christian-Albrechts-Universität zu Kiel, Kiel, Germany

**Keywords:** *Halichondria panicea*, sponge, virus, microbial symbiont, virus-host interaction, defense system, gene transfer agent

## Abstract

Sponges are complex holobionts/metaorganisms and important models for host-microbe interactions, yet their viral communities remain poorly understood. Here, we characterized the diversity of viruses associated with the marine sponge *Halichondria panicea* from different locations in the North Atlantic and Baltic Sea. Most sponge-associated viruses were also detected in the surrounding seawater, while little evidence was found for a shared sponge-specific core virome across locations. A subset of viruses that were enriched in sponges over seawater was explored further. Its functional potential included diverse auxiliary genes of metabolic functions, particularly nucleotide and cofactor metabolism, as well as bacterial cell surface modification. At the community level, the predicted viral anti-defenses broadly correspond to the predicted microbial defense classes, suggesting an evolutionary arms race between viruses and their microbial hosts within the sponge holobiont. Furthermore, the diverse defense systems identified on the genomes of the dominant bacterial symbiont “*Candidatus* Halichondribacter symbioticus”, together with variation in defense gene content and sequence, suggest that viruses contribute to genomic diversification of the major sponge symbiont. Finally, a gene transfer agent was identified on the genome of “*Ca.* H. symbioticus”, which represents a mechanism for horizontal gene transfer and DNA exchange within this symbiont population. Overall, our results indicate that viruses are dynamic components of the *H. panicea* microbiome and contribute to genome diversification of the main sponge symbiont “*Ca.* H. symbioticus”.

## 1. Introduction

Sponges (Porifera) represent an early-diverging metazoan phylum [1] and play key ecological roles in benthic ecosystems where they provide a habitat for diverse macroorganisms, link benthic and pelagic systems, and contribute to nutrient cycling [2,3]. Sponges are known to be associated with taxonomically highly complex microbiomes, with more than 40 microbial phyla reported across sponge species [4,5]. In the so-called “high microbial abundance” (HMA) sponges, dense and diverse microbial communities, including Acidobacteria, Chloroflexi*, Ca.* Poribacteria among many others, are located primarily extracellularly within their mesohyl matrix [4,6]. The Baltic Sea sponge *Halichondria panicea* is a representative of the “low microbial abundance” (LMA) sponges. In LMA sponges, microbial consortia are sparse and the microbial profiles are dominated by Alpha- or Gammaproteobacteria or Cyanobacteria [7]. While bacteria and archaea have been shown to contribute to various metabolic processes in the sponge holobiont and also defense against predators [8], viruses are still largely missing from this framework.

Viruses are the most abundant biological entities in the ocean and major players in the global ecosystem [9]. Sponge holobionts are constantly exposed to viral particles through their continuous filtration of large volumes of seawater, up to thousands of liters per kg sponge per day [10,11]. Metagenomic analysis revealed that viral community compositions of sponges often show individual-specific patterns and differ in composition from surrounding seawater [12–15]. HMA and LMA sponge viromes differ in diversity and predicted functional gene profiles, with nitrogen metabolism-related genes enriched in HMA sponge viromes and antimicrobial activity-related genes enriched in LMA sponge viromes [14]. Microbes associated with both HMA and LMA sponges further encode diverse antiviral defense systems, including restriction–modification, CRISPR-Cas and abortive infection systems [16–18]. In turn, sponge-associated viruses encode potential anti-defense factors, such as DNA methyltransferases that may protect viral DNA from host restriction [17]. Notably, ankyrin proteins encoded by HMA sponge-associated phages were shown to enable bacterial hosts to evade eukaryotic immune responses [13], providing an important example of how viruses may shape interactions within the sponge metaorganism.

The breadcrumb sponge, *Halichondria panicea*, is commonly found in shallow, intertidal zones of the North Atlantic and the Baltic Sea, where it attaches to rocks, algae and other hard surfaces [19]. Recent sequencing efforts have generated extensive genomic resources for the sponge *H. panicea* and its associated microbiota [20]. The microbiome of this LMA species is dominated by the order *Rhodobacterales* (*Alphaproteobacteria*), specifically a clade termed *Candidatus* Halichondribacter symbioticus in the genus Amylibacter [7]. This unusual symbiont clade is ubiquitously found in *H. panicea* across the North Atlantic [21], from the northernmost regions like Iceland to the Netherlands and the Baltic [7,16,22,23]. *Ca.* H. symbioticus is vertically transmitted through the reproductive stages [24,25] and remains uncultivated to this date. Besides this dominant symbiont, additional bacterial clades (*e.g.*, *Actinobacteria*, *Alphaproteobacteria* (other than *Ca.* H. symbioticus), *Betaproteobacteria*, *Gammaproteobacteria*, *Cytophagia*, *Flavobacteriia*, *Bacteroidetes*, and *Cyanobacteria*) frequently associate with *H. panicea* [16,26–28]. The virome of *H. panicea* has previously been investigated alongside those of two other White Sea sponge species, revealing extensive unclassified viral diversity across the sponge viromes [16].

In the present study, we investigated diversity, function and host predictions of viruses associated with *H. panicea* sponges from different geographic regions. We secondly explored the potential impact of viruses on the genomes of the dominant sponge symbiont, “*Ca*. H. symbioticus”, by examining its defense gene repertoires. Together, our analyses provide insights into viral ecology in *H. panicea* sponges and the potential role of virus-host interactions in bacterial symbiont genome diversification.

## 2. Materials and Methods

### 2.1 Data collection

Publicly available metagenomic datasets of *H. panicea* [16,20,29,30] were retrieved from NCBI and originate from the Oosterschelde Estuary, Netherlands (PRJNA742377); Kerteminde Fjord, Denmark (PRJNA753045); and Kandalaksha Bay, Russia (PRJNA781598). In addition, we included our metagenomic data from Kiel Fjord (PRJEB64257 and PRJNA1396601). Notably, the Kandalaksha Bay dataset included both microbe-enriched metagenomes and viromes for sponge and seawater, whereas the Kiel Fjord datasets included short-read metagenomes (PRJEB64257), as well as long-read metagenomic and MetaHiC data (PRJNA1396601). Accession numbers and additional details are provided in Figure 1 and Table S1.

**Figure 1.**
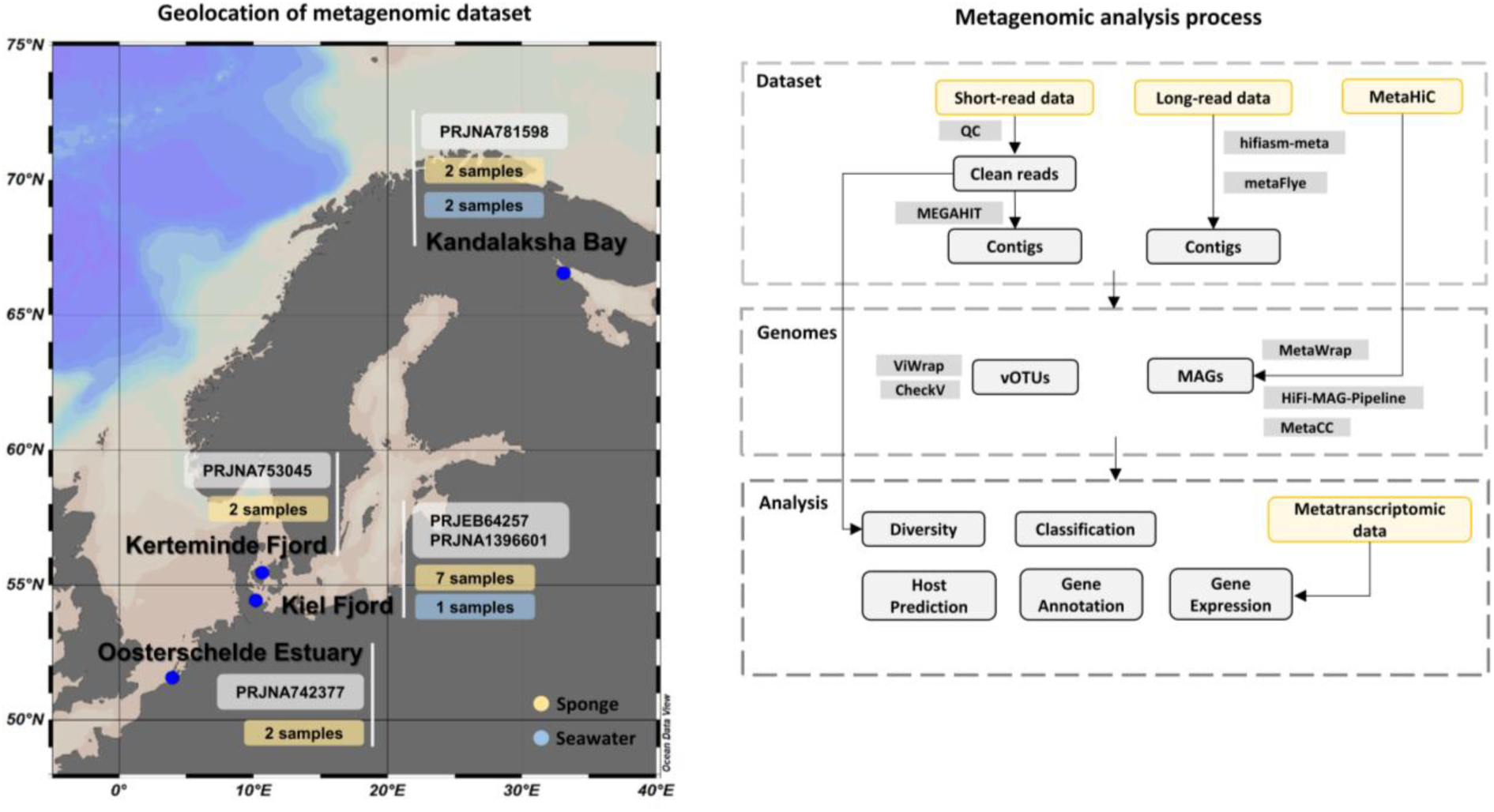
**Sponge metagenomic sample locations and data information** collected from the Baltic and the White Sea alongside the metagenomic analysis workflow applied in this study. The Bioproject IDs for publicly available metagenomes are shown on the map together with the total number of samples in each location.

### 2.2 Metagenomic assembly and binning

For short-read metagenomic datasets, quality control, assembly, and binning were performed using MetaWRAP v1.3.2 [31]. Briefly, raw reads were quality-filtered and trimmed, and sponge host reads were removed by mapping against the available host reference genome (Accession number: GCF_963675165.1). Clean reads were assembled using MEGAHIT v1.1.3 [32] independently for each sample. A co-assembly was also performed for the six metagenomes from Kiel Fjord generated from two *H. panicea* individuals collected at the same location and time point. Metagenome-assembled genomes (MAGs) were reconstructed using a combination of MaxBin2 v2.2.6, MetaBAT2 v2.12.1, and CONCOCT v1.0.0 [33–35], followed by bin refinement and reassembly. MAGs were filtered to retain those with estimated completeness ≥50% and contamination ≤10% [36]. The MAGs were subsequently dereplicated at 95% average nucleotide identity (ANI) using dRep v3.4.0 [37], resulting in 132 representative MAGs.

For long-read metagenomic data, assemblies were generated using hifiasm-meta (default) and metaFlye v2.8.3 (parameters: --meta --pacbio-hifi --keep-haplotypes --hifi-error 0.01) [38,39]. Genome binning was performed with the HiFi-MAG-Pipeline, integrating results from MetaBAT2 and SemiBin2 with default parameters [35,40,41]. Additionally, MetaCC v1.2.0 (-e DpnII -e HinfI) was used to incorporate MetaHiC data for improved binning [42]. Bins were further refined with the bin_refinement module in MetaWRAP (-c 50 -x 10), 6 MAGs with completeness ≥ 50% and contamination ≤ 10% were retained [31,36].

### 2.3 Viral identification, taxonomic classification and diversity

We identified viral contigs from all assembled contigs using ViWrap v1.3.1 [43] in vb-vs-dvf mode, which integrates predictions from the overlap of VIBRANT, VirSorter2, and DeepVirFinder [44–46]. Viral operational taxonomic units (vOTUs) were defined by clustering viral contigs with the CheckV scripts at 95% ANI and 85% alignment fraction, following operational standards [47,48]. Host contamination regions identified by CheckV v1.0.1 were removed from viral contigs [48]. Taxonomic classification of viral sequences was performed by integrating results from geNomad v1.8.0 and vConTACT3 v3.0.5 using default parameters [49,50].

For vOTU abundance, clean reads were mapped to viral contigs using Bowtie2 v2.5.4 with default parameters [51], and BAM files were analysed with MetaPop using default settings [52]. A viral contig was considered detected in a sample when ≥75% of its reference length was covered and its reported depth was ≥1×. Abundance analyses used the normalized abundance values output by MetaPop. Beta diversity of viral communities was assessed using Bray-Curtis dissimilarity based on relative abundance matrices with the R packages “vegan” and “ape” [53,54]. Diversity plots were generated using the ggplot2 package [55].

### 2.4 Viral functional gene annotation

Annotation of representative genomes of vOTUs was performed using DRAM-v v1, InterProScan v5.74, and VIBRANT v1.2.1 with default parameters [44,56,57]. Based on genomic context, we manually searched for auxiliary metabolism genes (AMGs) and eukaryotic-like proteins (ELPs), retaining only genes located within viral genomic regions and flanked by viral genes. Anti-defense genes encoded by viruses were identified using DefenseFinder v2.0 (-A -dbtype gembase) and dbAPIS (HMMscan: coverage >0.7, score >30; diamond: cover >0.7, pident >30) [58,59].

### 2.5 Viral host prediction

Putative hosts for vOTUs were predicted using iPHoP v1.4.1 [60]. MAGs generated from this study were added to the iPHoP reference database (Jun_2025_pub_rw). Host-based predictions with a confidence score greater than 90 were retained. For predictions based on the iPHoP reference database, only those supported by CRISPR spacer matches or BLAST hits were retained. Network and Sankey plot visualizations were performed online using ChiPlot (https://www.chiplot.online/).

### 2.6 Microbial identification, taxonomic classification and diversity

Short-read samples were processed with phyloFlash v3.4.2 (-almosteverything) [61] to reconstruct SSU rRNA sequences and map them to the SILVA SSU reference database v138.1, enabling estimation of prokaryotic taxonomic unit abundances. Beta diversity was assessed using Bray-Curtis dissimilarity based on relative abundance matrices with the R package “vegan” and “ape” [53,54]. Diversity plots were generated using the ggplot2 package [55].

Taxonomic classification of all MAGs was performed using the “classify_wf” command in GTDB-Tk v2.4.0 [62], applying default parameters and using the GTDB database version 220. Conserved bacterial single-copy marker genes identified by GTDB-Tk were concatenated into a multiple sequence alignment, and a maximum-likelihood phylogeny was inferred using IQ-TREE v2 (-m MFP -B 1000) [63].

### 2.7 Comparative genomics and microdiversity analysis of “Ca. H. symbioticus”

For comparative genomics, we retrieved two “*Ca.* H. symbioticus” genomes (Accession numbers: GCA_959347345.1 and GCA_959347425.1) from the NCBI database. We also recovered additional “*Ca*. H. symbioticus” MAGs from the same dataset, three of them with estimated completeness of at least 75% and contamination no greater than 5% by CheckM2 v1.1.0 [64]. Comparative genomic analyses were performed using Anvi’o v8 [65], with functional annotation. Defense systems in MAGs were also annotated using DefenseFinder v2.0 (-dbtype unordered) [58].

Microdiversity within “*Ca*. H. symbioticus” populations was estimated in Anvi’o v8 [65,66] by mapping clean reads to a representative high-quality genome Hsym_MAG3 consisting of a single contig (2.40 Mb) with a completeness of 99.2% using “anvi-gen-variability-profile”. Gene-level fixation index (FST) values were calculated using “anvi-gen-fixation-index-matrix”. Selection pressure was evaluated by calculating the ratio of nonsynonymous to synonymous polymorphism rates (pN/pS) with the command “anvi-get-pn-ps-ratio”.

### 2.8 Gene transfer agent identification and analysis

We identified Gene transfer agent (GTA)-like elements in “*Ca.* H. symbioticus” based on genome annotation and predictions from GTA-Hunter [67]. Reference RcGTA sequences were obtained from the genome of *Rhodobacter capsulatus* SB1003 (accession no. GCF_000021865.1). Synteny comparisons of GTAs were performed and visualized using Clinker [68]. Further confirmation was obtained by identifying homologs of the terminase large subunit (TerL) in these GTAs and conducting phylogenetic reconstruction with reference sequences [69]. Protein sequences were aligned using MAFFT v7.525 (-dash) and trimmed with ClipKIT v2.7.0 (option: -gappy) [70,71]. Phylogenetic reconstruction was performed using IQ-TREE v2.3.6 with the model (Q.pfam+F+R9) selected by ModelFinder [63,72]. Potential MGEs were screened using IslandViewer 4 [73], geNomad v1.8.0 [49], macsyfinder v2.0 with the ICEscan v2.0 database (options: --hmmer hmmsearch --models ICEscan all --replicon-topology linear) [74,75], ISEScan [76], and IntegronFinder v2.0 (--local-max --linear) [77], but no convincing candidates were detected.

### 2.9 Gene expression analysis

Metatranscriptomic data of *H. panicea* were downloaded from the BioProject PRJNA1274490 (n = 31), PRJNA374707 (n = 12) and PRJEB49864 (n = 14). Detailed sample information is provided in Table S1. Raw reads were quality-controlled and trimmed using fastp v1.0.1 with default parameters [78]. Ribosomal RNA reads were removed using SortMeRNA v4.3.7 default settings [79]. The remaining reads were mapped against the reference host genome of *H.panicea* (Accession number: GCF_963675165.1) using Bowtie2 v2.5.4 (--very-sensitive) [51] to remove sponge host reads. Cleaned non-host reads were mapped to the “*Ca*. H. symbioticus” reference genome using Salmon v1.10.3 with default quant parameters [80].

## 3. Results and discussion

### 3.1 Diverse viral communities are present in the sponge *H. panicea*

We report a metagenomic analysis of the *H. panicea* sponge-associated viral community derived from public metagenome datasets ranging from the White Sea (Russia) to the Baltic Sea (Germany). The identified viruses were clustered into 6,862 viral operational taxonomic units (vOTUs), of which 391 were classified by CheckV as medium-quality or higher (Figure S1; Table S2). These vOTUs were mainly assigned to the realms Duplodnaviria (n = 6,218) and Varidnaviria (n = 419) (Figure 2A). Within Duplodnaviria, vOTUs were assigned to the class Caudoviricetes (n = 6,218), with further taxonomic assignments primarily to family Kyanoviridae (n = 72), Autographiviridae (n = 59), and Schitoviridae (n = 40) (Figure 2A; Figure S2). We also identified numerous vOTUs classified as Crassvirales (n = 363). These viruses were originally discovered through cross-assembly of human gut metagenomes and are considered among the most abundant bacteriophages in the human gut; related sequences have also been detected in environmental metagenomes [81,82]. Their presence in sponges may reflect terrestrial inputs and phages infecting marine environmental or symbiotic Bacteroidota. Most Caudoviricetes vOTUs (n = 5605) could not be assigned below the class level, consistent with the limited taxonomic resolution of environmental phages in current reference databases. These vOTUs highlight the diversity recovered from *H. panicea*, although their taxonomic novelty remains to be resolved.

**Figure 2.**
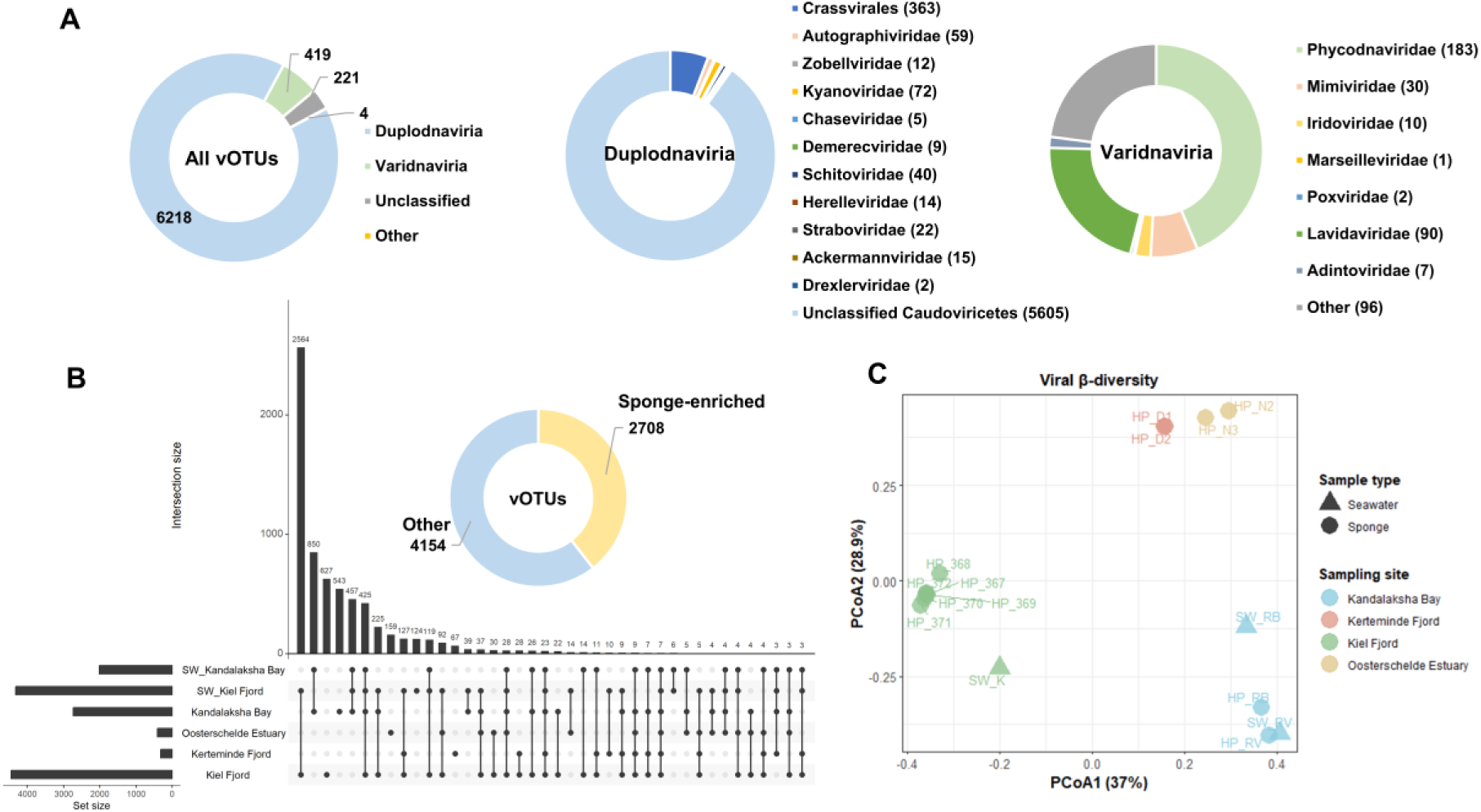
Viral classification and diversity in *H. panicea*. (A) Classification of vOTUs from *H. panicea* samples. The left panel shows classification at the realm level, the middle panel shows vOTUs assigned to Duplodnaviria, and the right panel shows vOTUs assigned to Varidnaviria. (B) Enrichment and geographic overlap of vOTUs among the different locations. The upper panel shows the number of vOTUs enriched in sponge samples from Kiel Fjord and Kandalaksha Bay, defined as having at least 10-fold higher relative abundance than in the corresponding adjacent seawater samples. The lower panel shows the number of sponge vOTUs shared across different geographic locations. (C) Beta diversity of viral communities across different samples.

Within the Varidnaviria, giant viruses known to infect eukaryotes were detected [83], including Phycodnaviridae (n = 183) and Mimiviridae (n = 30), as well as virophages belonging to Lavidaviridae (n = 90). Although there is currently no direct evidence that sponges themselves are infected by viruses, sponges harbor diverse eukaryotic symbionts such as algae and amoebae [84], which can also be virus hosts. A small number of single-stranded DNA viruses (n = 2) belonging to Microviridae were also identified (Table S2). Overall, consistent with previous observations from sponges and other marine invertebrates [14,15,85], phages constituted the predominant fraction (90.6%) of the *H. panicea* virome, whereas a smaller fraction (5.3%) was assigned to viral groups potentially associated with eukaryotic hosts.

To further characterize the diversity of vOTUs, quality-controlled reads from each sample were mapped back to the 6,862 *H. panicea* vOTUs, resulting in a common metric of vOTU abundance across different samples and a proxy for their presence or absence in a habitat (Figure 2B). The majority of vOTUs (74.8%) were detected in both sponge and seawater samples. Among vOTUs detected exclusively in sponges (21.6%), 94.1% of that fraction were restricted to a single geographic location, whereas 5.9% were shared among sponges from multiple locations. Using a defined detection threshold (≥75% genome coverage breadth and ≥1× mean depth), no sponge-excluded vOTU was detected across all four regions. We also observed that viral beta-diversity exhibited geographic structuring (Figure 2C), with sponge viral communities differentiated by location (PERMANOVA, R^2^ = 0.896, F = 22.92, P < 0.001). In summary, the sponge viral communities were more similar to their local seawater viral communities than to those of sponges from other regions. This apparent lack of a viral core community in *H. panicea* sponges may reflect the relatively low microbial biomass as a LMA sponge, as well as the high genetic diversity of viruses [86]. Notably, differences in library preparation and sequencing depth across the dataset may also have influenced vOTU detection.

### 3.2 Sponge-enriched viruses encode auxiliary viral genes and anti-defense systems

Although sponges and seawater shared most vOTUs, approximately 39.4% of vOTUs (n = 2703) were at least tenfold more abundant in sponge samples than in adjacent seawater from Kiel Fjord or Kandalaksha Bay (Figure 2B). We therefore examined the functional potential of these sponge-enriched vOTUs. We identified potential auxiliary viral genes (AVGs), which are predicted to redirect host metabolism during infection, as well as genes auxiliary to other viral functions [87]. From sponge-enriched vOTUs, we identified several AVGs, including genes potentially involved in diverse metabolic pathways and genes implicated in host interactions (Figure 3A, Table S3). The most frequent metabolic genes were related to nucleotide metabolism, including ribonucleotide reductases (*nrdA*, *nrdB*, *nrdD*), thymidylate synthesis (*comEB*, *dut*, *tdk*, *thyA*, *thyX*), purine and pyrimidine metabolism (*purA*, *purN*, *guaC*, *pyrD*, *pyrF*), and nucleotide salvage and maintenance genes (*adk*, *dnk*, *dNMPK*, *ppk*, *mazG*), suggesting the extensive potential of sponge-enriched viruses to reprogram host nucleotide metabolism. Viral replication requires substantial nucleotide resources, and some hosts can defend viral infection by depleting their nucleotide pools [88]. In response, viruses may carry a broader repertoire of nucleotide metabolism AMGs to sustain genome replication.

**Figure 3.**
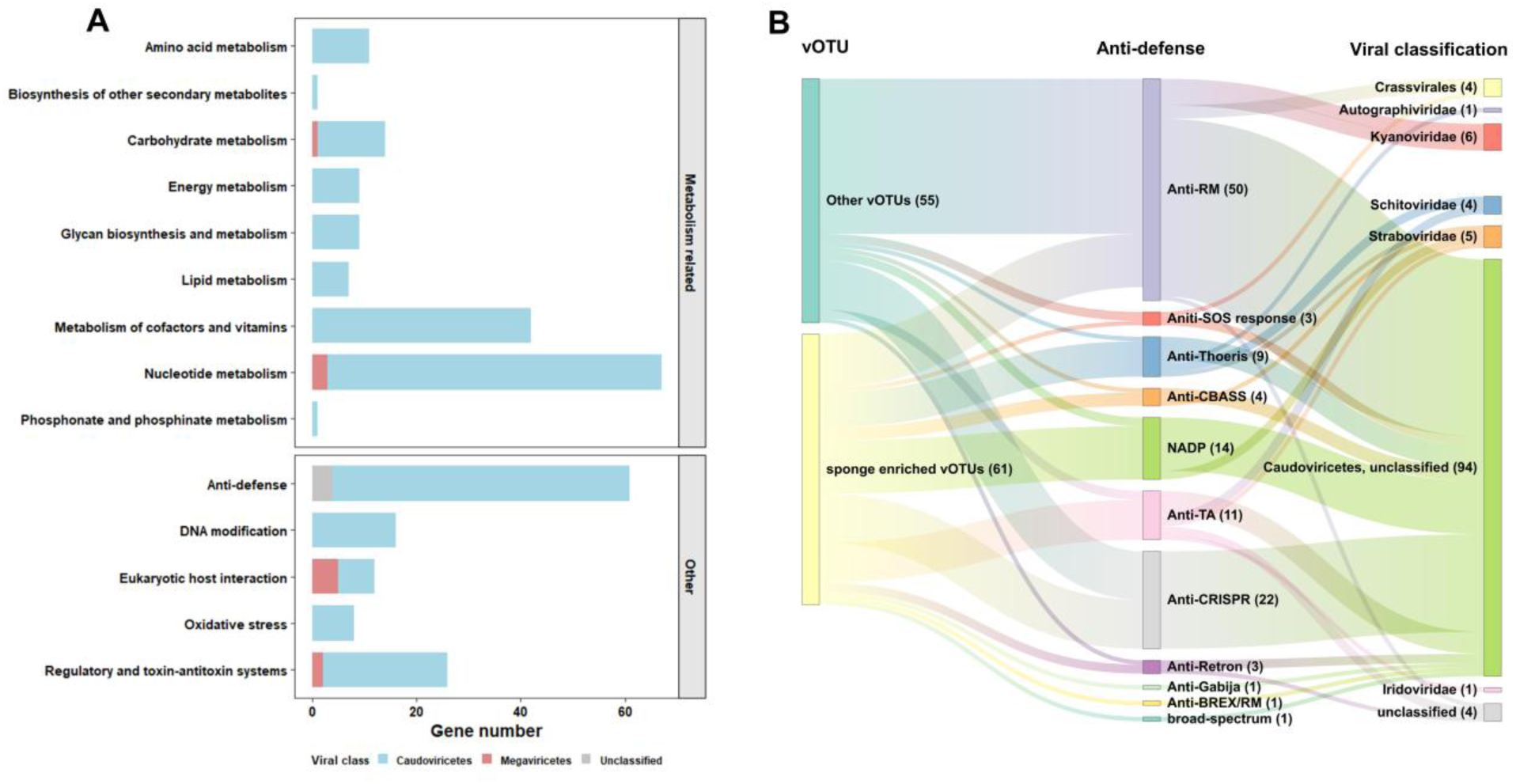
Putative auxiliary viral genes (AVGs) and anti-defense repertoire in vOTUs. (A) Number of AVGs from sponge-enriched vOTUs categorized by potential functional groups. Categories were grouped into metabolism related functions and other functions. Bars show gene counts and are colored by viral class. (B) Sankey plot showing the distribution of predicted anti-defense genes across viral classification and anti-defense categories.

Cofactor metabolism-related AVGs, including genes involved in folate/one-carbon, NAD, cobalamin, and quinone metabolism, may support nucleotide biosynthesis and energy metabolism during infection. Several AVGs were also associated with cell-envelope biogenesis and glycan modification, including *galE*, *ugd*, *rfbB*, and *waaF* (Figure 3A; Table S3). By modifying surface polysaccharides, these genes may affect phage susceptibility, biofilm formation, or recognition of symbionts by the sponge host [22,89,90]. ELPs and ubiquitin-conjugating enzymes were additionally detected in giant viruses and phages and may facilitate immune evasion or modulation of host cellular processes [13,91]. However, viral enrichment in sponge tissues may also reflect selective filtration or retention. Therefore, these functions indicate genetic potential, and further evidence is needed to establish.

We further detected multiple viral anti-defense genes (Figure 3; Table S3), with anti-restriction-modification (anti-RM), anti-CRISPR, and NAD⁺-related systems being the most abundant categories (Figure 3B, Table S3). Despite representing a smaller fraction of the total vOTUs, sponge-enriched viruses carried both a higher number and a greater diversity of predicted anti-defense genes than non-sponge-enriched viruses. Most vOTUs carrying predicted anti-defense genes encoded one anti-defense system (91%), while the maximum number detected in a single viral sequence was four. Anti-RM genes, including *ard*, *mom*, and *dam*, were among the most frequently detected in viral sequences and may protect viral genomes through DNA mimicry or modification [92]. Putative CRISPR-Cas evasion genes were dominated by APIS131/*vcrx091*-like homologs, although an AcrIF8-like gene was also detected. Additional genes potentially targeted CBASS, Thoeris, retron, and NAD-depleting defense systems, including *Acb*, *Tad2*, *Rad*, and *NARP*. The diversity of anti-defense genes highlights the ongoing evolutionary arms race between viruses and their microbial hosts.

### 3.3 Defense repertoires in predicted viral hosts suggest bacterial-viral arms race

To infer the potential bacterial hosts of these viruses, we integrated MAGs from our study into the iPHoP database [60]. Viruses were predicted to infect hosts from 15 prokaryotic phyla (Figure 4A). Overall, predicted hosts of sponge-enriched vOTUs were assigned to Rhodobacterales, Flavobacteriales, and Campylobacterales, whereas those of other vOTUs included Flavobacteriales, Verrucomicrobiales, and Nitrosococcales (Figure 4A). More specifically, host linkages based on MAGs recovered in this study (Figure 4B) showed predicted hosts from seven microbial families (27 MAGs), including Rhodobacteraceae, Flavobacteriaceae, and Nitrosopumilaceae (Figure 4B; Figure S3; Table S4). Within the sponge-enriched vOTUs, predicted host linkages involved 12 MAGs, including the dominant symbiont “*Ca*. H. symbioticus” and members of Aquimarina and Parashewanella, genera previously recovered from marine sponges [93,94]. Notably, seven vOTUs were associated with the dominant sponge symbiont “*Ca.* H. symbioticus”, which belongs to Rhodobacterales (Table S4). Among them, five vOTUs were detected across all geographic locations. However, because these vOTUs encoded phage-like structural genes and were homologous to those encoded in the “*Ca*. H. symbioticus” genomes (Table S5), we therefore cannot exclude the possibility that these vOTUs represent fragments of prophages or gene transfer agents.

**Figure 4.**
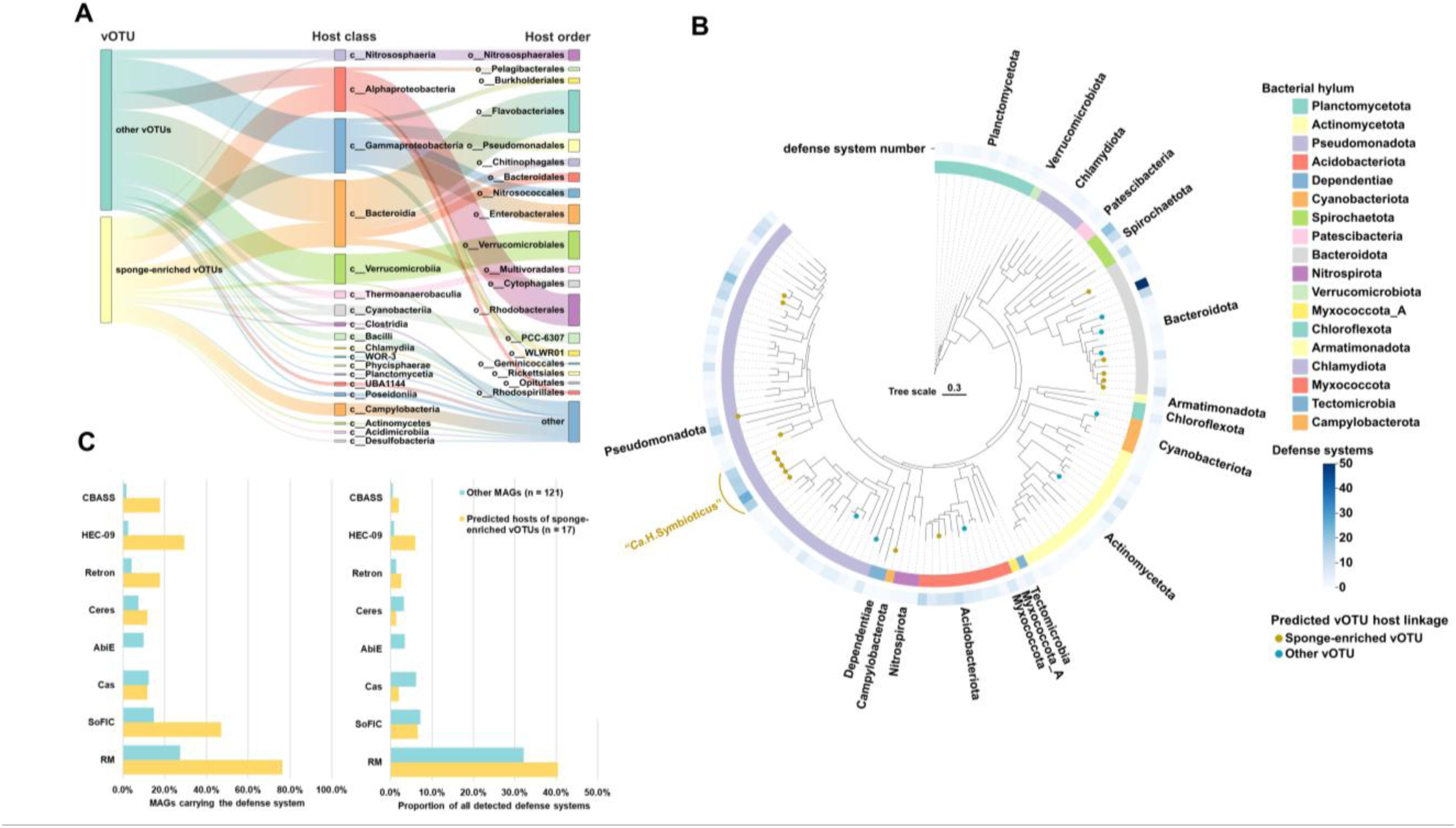
Prokaryotic viral host prediction and defense potential of MAGs. (A) Virus-host linkages inferred from host prediction methods based on BLAST and CRISPR matches, using both MAGs and the iPHoP database. (B) Phylogenomic tree of MAGs, with heatmap annotations showing the number of predicted defense genes in each MAG. Black dots indicate MAGs predicted as viral hosts. (C) Defense system profiles of MAGs predicted to be hosts of sponge-enriched vOTUs (n = 17) and the other MAGs (n = 121). The left plot shows the percentage of MAGs carrying each selected defense system, the right plot shows the proportion of all detected defense system occurrences represented by each type within each group. Only eight main system types are shown.

Among the 138 dereplicated MAGs recovered from *H. panicea* metagenomics (135 bacterial and 3 archaeal MAGs), 88 were predicted to carry viral defense systems (Figure 4B; Table S6). In total, 92 types of defense systems were identified, with the most defense-rich MAG encoding up to 50 predicted defense systems (Figure 4B). The most frequently detected defense categories were RM systems (137 occurrences across 33% of MAGs), involved in foreign DNA restriction [95], SoFIC systems (30 occurrences across 19% of MAGs), which have been implicated in abortive-infection defenses [96], and CRISPR-Cas systems (28 occurrences across 12% of MAGs), which mediate adaptive immunity [97]. The viral anti-defense repertoire broadly corresponded to prevalent microbial defense categories, with anti-RM and anti-CRISPR genes frequently detected in the viral fraction (Figure 3B; Figure 4C). Predicted viral anti-TA genes were also detected alongside microbial defenses involving toxin–antitoxin mechanisms, including AbiE and SoFIC [96,98]. These findings suggest a potential viral-microbe arms race within the sponge holobiont.

Among the 17 MAGs predicted to be hosts of sponge-enriched vOTUs, RM (76.5% vs 27.3%), SoFIC (47.1% vs 14.9%), and HEC-09 (29.4% vs 2.5%) were detected more frequently than among the other 121 MAGs (Figure 4C). RM and HEC-09 also accounted for larger shares of all detected defense systems in the predicted-host group. By contrast, CRISPR–Cas was detected in similar proportions of MAGs in both groups (11.8% vs 12.4%). Previous studies revealed that sponge microbiomes harbor diverse microbial defense systems [16,18]. By examining defense repertoires in the context of predicted hosts of sponge-enriched vOTUs, the higher detection frequencies of RM, SoFIC, and HEC-09, but not CRISPR-Cas, identify specific defenses and microbial lineages associated with the sponge-enriched viral fraction. This provides a more focused basis for investigating virus-microbe interactions in *H. panicea*, while the predicted links do not establish whether these systems act against the corresponding viruses due to the limitation of host prediction.

### 3.4 “*Ca*. H. symbioticus” encodes an array of defense genes

The dominant symbiont “*Ca*. H. symbioticus”, accounts for up to 75% of 16S rRNA gene amplicon reads [7,25] and represents a likely target for viral infection. In order to characterize its potential for viral defenses, we selected three reconstructed “*Ca*. H. symbioticus” MAGs with >75% completeness and <5% contamination (this study), together with two publicly available MAGs downloaded from NCBI (GCA_959347345.1, GCA_959347425.1). These five MAGs were clustered into three groups based on genomic similarity, with higher ANI values within groups (∼96.7%) and lower ANI values between groups (∼94.5%), suggesting genomic divergence approaching species boundaries [99], (Figure 5A). Across these genomes, 57% of genes were conserved as single copies across all genomes, while singletons (genes detected in only one genome) accounted for approximately 6% of all genes. Defense genes, multiple surface polysaccharide variation genes, DNA modification and processing, and ELPs were present among singletons (Table S7).

**Figure 5.**
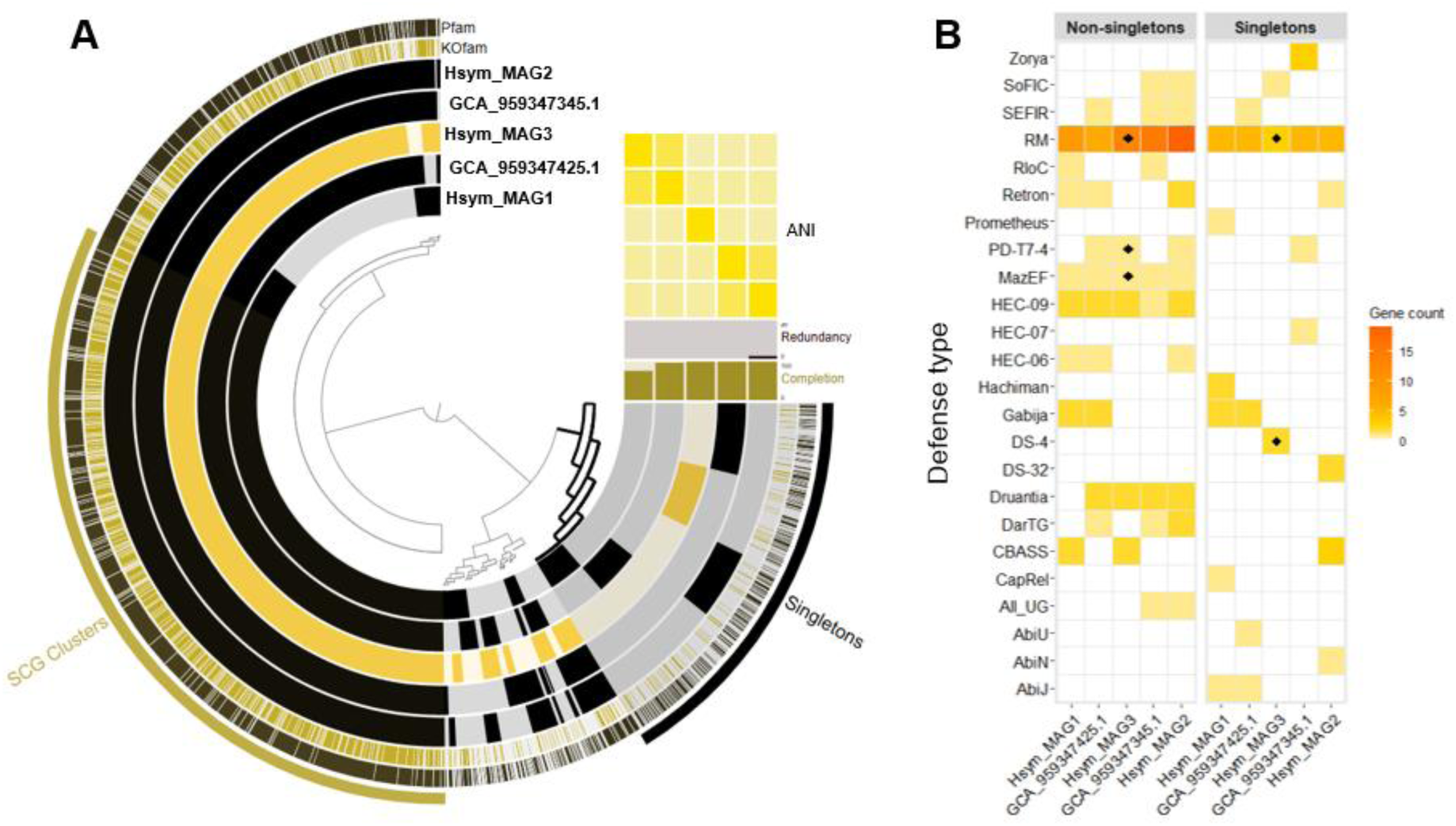
Comparative genomic analysis of “*Ca.* H. symbioticus” and their defense genes. (A) The Comparative genomic analysis of putative “Ca. H. symbioticus” MAGs which were analyzed and visualized with the Anvi’o interactive interface. The appended yellow heatmap shows the pairwise average nucleotide identity (ANI: 94.5-96.7%) between the genomes. Hsym_MAG3 was used as the reference genome for microdiversity analysis and is highlighted in yellow. (B) Heatmap showing the number of defense genes in non-singleton and singleton gene clusters across genomes. Black dots in the Hsym_MAG3 column indicate genes with pN/pS >1 in the metagenomic dataset.

Notably, defense-related genes were the largest functional category among singletons, accounting for 34% of annotated singletons and 10% of all singletons. Defense-related gene clusters were significantly more likely to occur as singletons than non-defense clusters (56% versus 20%; Fisher’s exact test, odds ratio = 5.03, P = 4.19 × 10⁻¹³).

To further investigate population-level variation in defense genes, we assessed the microdiversity within “*Ca*. H. symbioticus” by mapping metagenomic reads against the reference genome Hsym_MAG3 (GCA_062037476.1), comprised of a single contig and 99.2% completeness. We calculated the ratio of nonsynonymous (pN) to synonymous (pS) polymorphism rates within “*Ca*. H. symbioticus” populations in each sponge metagenome. Among the 130 genes with pN/pS > 1 in at least one location, 28 were functionally annotated, including 8 defense-related genes and 5 ELP-encoding genes (Table S8). Both categories were significantly enriched among genes with pN/pS > 1 (defense: BH-adjusted P = 0.00089; ELPs: BH-adjusted P = 0.0032; two-sided Fisher’s exact tests). Gene-level FST analyses further showed significantly higher differentiation between than within locations for both defense genes and ELPs (BH-adjusted P < 0.002; Table S9). Defense genes were also more differentiated than other genes (median FST: 0.31 versus 0.15; P = 1.01 × 10⁻⁷), whereas ELPs were not (P = 0.205). Together, these patterns of variation and differentiation in defense genes suggest that phage pressure may have contributed to their diversification.

“*Ca.* H. symbioticus” genomes encode a rich and diverse repertoire of defense system types (Figure 5B; Table S10). Each genome also contained combinations of more than eight defense system categories, suggesting a substantial defensive arsenal. Among these, RM systems are the most abundant, while HEC-09 is detected in every genome. Other defense systems show more variable distributions across genomes. No CRISPR-Cas system was detected in the five “*Ca*. H. symbioticus” genomes. This suggests that they may rely primarily on defenses that do not depend on immune memory, although limited genome recovery prevents us from inferring lineage-wide absence of CRISPR-Cas.

Those defense systems collectively target multiple stages of phage infection. For instance, RM systems provide an early barrier by recognizing and cleaving invading DNA, whereas DarTG disrupts viral replication through DNA ADP-ribosylation [100]. CapRel and retrons may respond to phage proteins or infection-induced cellular perturbations [101,102], while CBASS and Thoeris use nucleotide-based signaling to activate growth arrest or abortive infection [103,104]. These suggest that phage infection exerts strong pressure on bacterial hosts, driving the evolution of diverse antiviral defense systems that target different stages of viral infection. Additionally, most defense genes (93%) encoded by the reference genome Hsym_MAG3 showed detectable transcriptional signals (Table S11), supporting their potential functional activity.

We also examined the genomic organization of defense genes, which occurred both in clusters and at dispersed loci (Figure S4). MGEs are considered major drivers of HGT for these defense systems [105]. However, no canonical genomic islands or MGEs (i.e., prophages, plasmids, ICEs, or insertion sequences) were detected. Nevertheless, the presence of site-specific recombinases near some defense genes suggests that these regions may retain recombination potential or originate from past integration events (Figure S4) [106].

### 3.5 Gene transfer agents as a potential mechanism for HGT in “*Ca.* H. symbioticus”

“*Ca.* H. symbioticus” belongs to the order Rhodobacterales, in which gene transfer agent (GTA)-like gene clusters are widespread and well characterized [107]. GTAs are phage-derived, host-encoded particles that package fragments of bacterial DNA and deliver them to recipient cells [108]. These properties enable horizontal gene transfer and population-level genetic diversification [109]. GTA-like genes were identified as single-copy clusters across the “*Ca.* H. symbioticus” genomes (Figure 6A; Table S12). Phylogenetic analysis of the TerL proteins encoded by these GTA-like sequences showed that they cluster with type II GTAs of Alphaproteobacteria (Figure S5) [69]. The core GTA cluster identified in “*Ca.* H. symbioticus” includes genes involved in DNA packaging, head, and tail morphogenesis. Compared to the well-studied RcGTA of *Rhodobacter capsulatus* [110], “*Ca.* H. symbioticus” GTAs lacked a homolog of the small terminase subunit. This may be due to the small size of TerS proteins and their low sequence conservation, which makes them difficult to detect [111]. The “*Ca*. H. symbioticus” genome also encoded several regulatory genes and other genes previously implicated in GTA function, including release, attachment, and maturation (Figure 6B). In addition, the core GTA cluster showed transcriptional evidence in multiple metatranscriptomic samples (Table S13). This pattern suggests that the region is not a silent remnant but a conditionally active module subject to environmental or host-dependent regulation.

**Figure 6.**
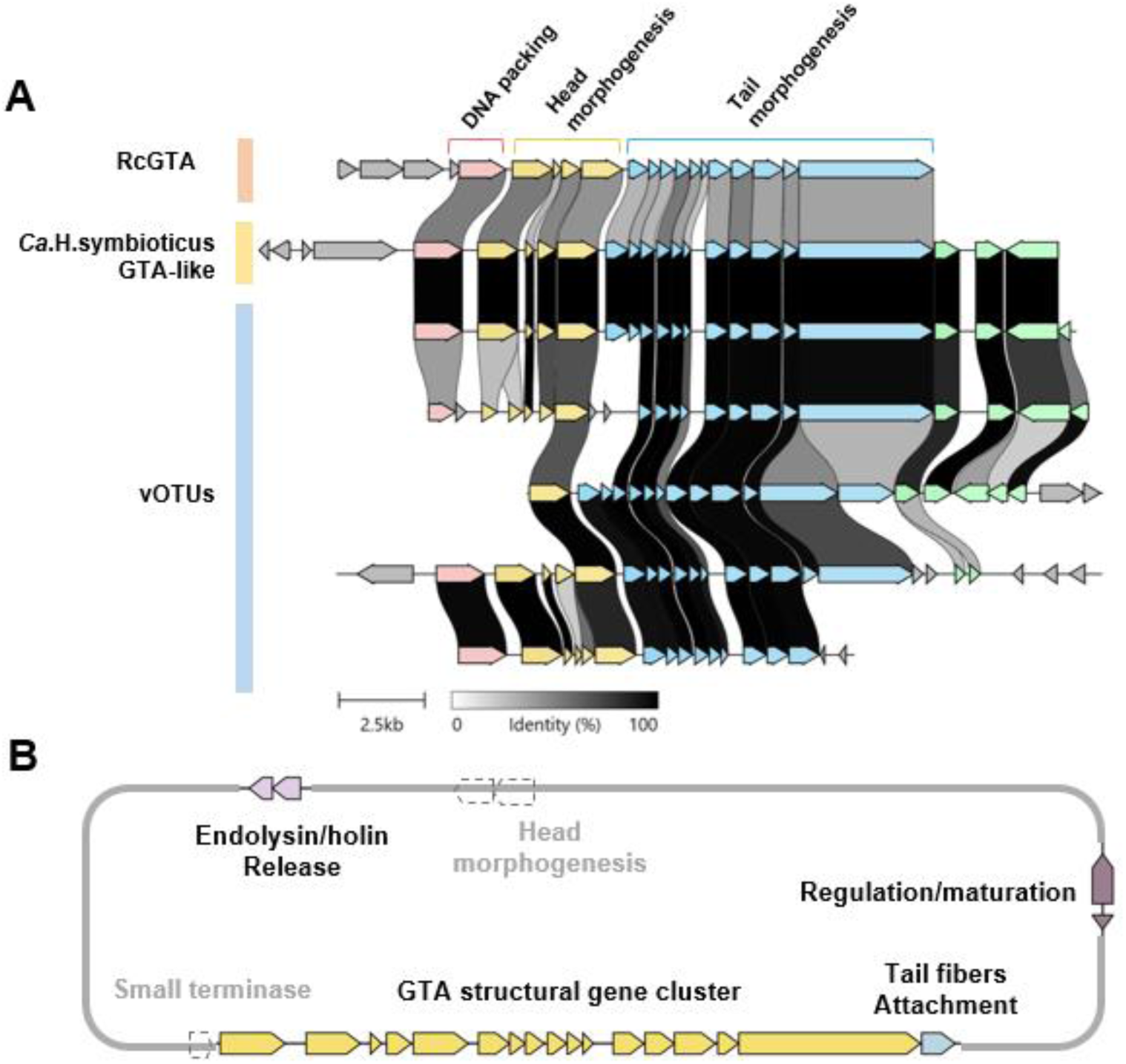
Genomic structure of GTA-like gene clusters. (A) Synteny comparison of the reference RcGTA [110,112] cluster with GTA-like regions identified in “*Ca.* H. symbioticus” genomes and homologous sequences detected in viral vOTUs. (B) Schematic representation of the putative GTA gene cluster (position 1168868-1184021 bp) and related genes in the “Ca. H. symbioticus” MAG Hsym_MAG3. The circular layout is used for visualization and does not establish chromosome circularity.

GTA-mediated gene transfer has been demonstrated in natural marine microbial assemblages following experimental addition of GTA particles [113]. Under stressful conditions, lysis of a subset of cells and release of GTA particles carrying host DNA may facilitate the flow of genetic material within the population, potentially enhancing community-level adaptation [108]. Although no other mobile genetic elements (e.g., prophages, plasmids, or integrative and conjugative elements) were detected in its genome, the identification and transcription of a GTA-like gene cluster suggest a potential route for HGT in “Ca. H. symbioticus”. However, GTA-mediated DNA transfer and recipient capability remain to be demonstrated.

## 4. Conclusions

Our results show that the viromes of LMA sponge *H. panicea* collected from different geographic regions are more similar to the surrounding seawater than representing a core sponge virome. A subset of vOTUs, that was enriched in sponge tissues over seawater, was further characterized. The functional repertoire of sponge-enriched viruses suggests that they may influence microbial metabolism, cell surface properties, and host-defense interactions. The abundant anti-defense systems encoded in the *H. panicea* virome, broadly corresponding to a diverse repertoire of defense systems in MAGs, reflect an ongoing arms race between viruses and their microbial hosts in sponge metaorganisms. Our findings further suggest that viruses impose selective pressures, may result in symbiont diversification. Finally, gene transfer agents (GTAs) were identified on the genomes of the main symbiont, “*Ca.* H. symbioticus”. These phage-derived GTAs may constitute an important mechanism of horizontal gene transfer in “*Ca.* H. symbioticus” and thereby promote DNA exchange and genetic diversity. Together, our two-pronged approach from both the viral and bacterial perspective provides a comprehensive view of viral diversity, function, and virus-host associations on the one hand, and on the other, corresponding adaptations on the bacterial symbiont genomes.

## Acknowledgements

We thank members of the Hentschel lab and members of the CRC1182 “Origin and Function of Metaorganisms” for useful discussions. We thank Leon X. Steiner for his help with the metagenomic data. ChatGPT (GPT-5, OpenAI) was used to assist with troubleshooting code. The author directed the process, reviewed and tested the suggested code changes.

## Author contributions

Conceptualization: WS, UH; Formal analysis: WS; Visualization: WS; Supervision: DKN, UH; Funding acquisition: UH; Writing – original draft: WS; Writing – review & editing: WS, DKN, UH.

## Data availability

Publicly available datasets analysed in this study are listed in Table S1. The MAGs of “*Ca*. H. symbioticus” generated in this study have been deposited in NCBI under BioProject PRJNA1526201. The vOTU catalogue and MAGs are available at https://doi.org/10.5281/zenodo.22878555. Analysis scripts are available at https://github.com/Wenqing-S/Viral-diversity-and-phage-symbiont-interactions-in-the-marine-sponge-Halichondria-panicea.git

## Reference

1. Schultz DT, Haddock SHD, Bredeson JV et al. Ancient gene linkages support ctenophores as sister to other animals. Nature 2023;618(7963):110–7. 10.1038/s41586-023-05936-6.

2. Bell JJ. The functional roles of marine sponges. Estuarine, Coastal and Shelf Science 2008;79(3):341–53. 10.1016/j.ecss.2008.05.002.

3. Pawlik JR, McMurray SE. The Emerging Ecological and Biogeochemical Importance of Sponges on Coral Reefs. Annu Rev Mar Sci 2020;12(1):315–37. 10.1146/annurev-marine-010419-010807.

4. Hentschel U, Piel J, Degnan SM et al. Genomic insights into the marine sponge microbiome. Nat Rev Microbiol 2012;10(9):641–54. 10.1038/nrmicro2839.

5. Thomas T, Moitinho-Silva L, Lurgi M et al. Diversity, structure and convergent evolution of the global sponge microbiome. Nat Commun 2016;7(1):11870. 10.1038/ncomms11870.

6. Moitinho-Silva L, Steinert G, Nielsen S et al. Predicting the HMA-LMA Status in Marine Sponges by Machine Learning. Front Microbiol 2017;8:752. 10.3389/fmicb.2017.00752.

7. Knobloch S, Jóhannsson R, Marteinsson V. Bacterial diversity in the marine sponge Halichondria panicea from Icelandic waters and host-specificity of its dominant symbiont “Candidatus Halichondribacter symbioticus”. FEMS Microbiology Ecology 2019;95(1):fiy220. 10.1093/femsec/fiy220.

8. Pita L, Rix L, Slaby BM et al. The sponge holobiont in a changing ocean: from microbes to ecosystems. Microbiome 2018;6(1):46. 10.1186/s40168-018-0428-1.

9. Suttle CA. Marine viruses — major players in the global ecosystem. Nat Rev Microbiol 2007;5(10):801–12. 10.1038/nrmicro1750.

10. Hadas E, Marie D, Shpigel M et al. Virus predation by sponges is a new nutrient-flow pathway in coral reef food webs. Limnology and Oceanography 2006;51(3):1548–50. 10.4319/lo.2006.51.3.1548.

11. Reiswig HM. Water transport, respiration and energetics of three tropical marine sponges. Journal of Experimental Marine Biology and Ecology 1974;14(3):231–49. 10.1016/0022-0981(74)90005-7.

12. Laffy PW, Wood-Charlson EM, Turaev D et al. Reef invertebrate viromics: diversity, host specificity and functional capacity. Environmental Microbiology 2018;20(6):2125–41. 10.1111/1462-2920.14110.

13. Jahn MT, Arkhipova K, Markert SM et al. A Phage Protein Aids Bacterial Symbionts in Eukaryote Immune Evasion. Cell Host & Microbe 2019;26(4):542–550.e5. 10.1016/j.chom.2019.08.019.

14. Pascelli C, Laffy PW, Botté E et al. Viral ecogenomics across the Porifera. Microbiome 2020;8(1):144. 10.1186/s40168-020-00919-5.

15. Nguyen M, Wemheuer B, Laffy PW et al. Taxonomic, functional and expression analysis of viral communities associated with marine sponges. PeerJ 2021;9:e10715. 10.7717/peerj.10715.

16. Rusanova A, Fedorchuk V, Toshchakov S et al. An Interplay between Viruses and Bacteria Associated with the White Sea Sponges Revealed by Metagenomics. Life 2022;12(1):25. 10.3390/life12010025.

17. Wang W, Song W, Majzoub ME et al. Decoupling of strain- and intrastrain-level interactions of microbiomes in a sponge holobiont. Nat Commun 2024;15(1):8205. 10.1038/s41467-024-52464-6.

18. Horn H, Slaby BM, Jahn MT et al. An Enrichment of CRISPR and Other Defense-Related Features in Marine Sponge-Associated Microbial Metagenomes. Front Microbiol 2016;7. 10.3389/fmicb.2016.01751.

19. Goldstein J, Funch P. A Review on Genus Halichondria (Demospongiae, Porifera). JMSE 2022;10(9):1312. 10.3390/jmse10091312.

20. Hentschel U, Steiner L, Marulanda A et al. The chromosomal genome sequence of the bread-crumb sponge, Halichondria panicea (Pallas, 1766) (Suberitida: Halichondriidae) and its associated microbial metagenome sequences. Wellcome Open Res 2026;11:146. 10.12688/wellcomeopenres.25908.1.

21. Busch K, Slaby BM, Bach W et al. Biodiversity, environmental drivers, and sustainability of the global deep-sea sponge microbiome. Nat Commun 2022;13(1):5160. 10.1038/s41467-022-32684-4.

22. Schmittmann L, Franzenburg S, Pita L. Individuality in the Immune Repertoire and Induced Response of the Sponge Halichondria panicea. Front Immunol 2021;12:689051. 10.3389/fimmu.2021.689051.

23. Naim MA, Morillo JA, Sørensen SJ et al. Host-specific microbial communities in three sympatric North Sea sponges. FEMS Microbiology Ecology 2014;90(2):390–403. 10.1111/1574-6941.12400.

24. Carrier TJ, Schmittmann L, Jung S et al. Maternal provisioning of an obligate symbiont in a sponge. Ecology and Evolution 2023;13(5):e10012. 10.1002/ece3.10012.

25. Turon M, Díez-Vives C, Carrier TJ et al. Phagocytosis of microbial symbionts supports embryonic nutrition in the sponge Halichondria panicea. Microbiome 2026;14(1):211. 10.1186/s40168-026-02473-y.

26. Wichels A, Würtz S, Döpke H et al. Bacterial diversity in the breadcrumb sponge Halichondria panicea (Pallas). FEMS Microbiology Ecology 2006;56(1):102–18. 10.1111/j.1574-6941.2006.00067.x.

27. Lee OO, Wong YH, Qian PY. Inter- and Intraspecific Variations of Bacterial Communities Associated with Marine Sponges from San Juan Island, Washington. Appl Environ Microbiol 2009;75(11):3513–21. 10.1128/AEM.00002-09.

28. Rusanova A, Mamontov V, Ri M et al. Taxonomically different symbiotic communities of sympatric Arctic sponge species show functional similarity with specialization at species level. mSystems 2025;10(11):e01147–25. 10.1128/msystems.01147-25.

29. Dharamshi JE, Gaarslev N, Steffen K et al. Genomic diversity and biosynthetic capabilities of sponge-associated chlamydiae. ISME J 2022;16(12):2725–40. 10.1038/s41396-022-01305-9.

30. Strehlow BW, Schuster A, Francis WR et al. Metagenomic data for Halichondria panicea from Illumina and nanopore sequencing and preliminary genome assemblies for the sponge and two microbial symbionts. BMC Res Notes 2022;15(1):135. 10.1186/s13104-022-06013-3.

31. Uritskiy GV, DiRuggiero J, Taylor J. MetaWRAP—a flexible pipeline for genome-resolved metagenomic data analysis. Microbiome 2018;6(1):158. 10.1186/s40168-018-0541-1.

32. Li D, Liu CM, Luo R et al. MEGAHIT: an ultra-fast single-node solution for large and complex metagenomics assembly via succinct *de Bruijn* graph. Bioinformatics 2015;31(10):1674–6. 10.1093/bioinformatics/btv033.

33. Alneberg J, Bjarnason BS, Bruijn I de et al. Binning metagenomic contigs by coverage and composition. Nat Methods 2014;11(11):1144–6. 10.1038/nmeth.3103.

34. Wu YW, Simmons BA, Singer SW. MaxBin 2.0: an automated binning algorithm to recover genomes from multiple metagenomic datasets. Bioinformatics 2016;32(4):605–7. 10.1093/bioinformatics/btv638.

35. Kang DD, Li F, Kirton E et al. MetaBAT 2: an adaptive binning algorithm for robust and efficient genome reconstruction from metagenome assemblies. PeerJ 2019;7:e7359. 10.7717/peerj.7359.

36. Parks DH, Imelfort M, Skennerton CT et al. CheckM: assessing the quality of microbial genomes recovered from isolates, single cells, and metagenomes. Genome Res 2015;25(7):1043–55. 10.1101/gr.186072.114.

37. Olm MR, Brown CT, Brooks B et al. dRep: a tool for fast and accurate genomic comparisons that enables improved genome recovery from metagenomes through de-replication. The ISME Journal 2017;11(12):2864–8. 10.1038/ismej.2017.126.

38. Kolmogorov M, Bickhart DM, Behsaz B et al. metaFlye: scalable long-read metagenome assembly using repeat graphs. Nat Methods 2020;17(11):1103–10. 10.1038/s41592-020-00971-x.

39. Feng X, Cheng H, Portik D et al. Metagenome assembly of high-fidelity long reads with hifiasm-meta. Nat Methods 2022;19(6):671–4. 10.1038/s41592-022-01478-3.

40. Pan S, Zhao XM, Coelho LP. SemiBin2: self-supervised contrastive learning leads to better MAGs for short- and long-read sequencing. Bioinformatics 2023;39(Supplement_1):i21–9. 10.1093/bioinformatics/btad209.

41. Portik DM, Feng X, Benoit G et al. Highly accurate metagenome-assembled genomes from human gut microbiota using long-read assembly, binning, and consolidation methods. Preprint, bioRxiv, 11 May 2024, 2024.05.10.593587. 10.1101/2024.05.10.593587.

42. Du Y, Sun F. MetaCC allows scalable and integrative analyses of both long-read and short-read metagenomic Hi-C data. Nat Commun 2023;14(1):6231. 10.1038/s41467-023-41209-6.

43. Zhou Z, Martin C, Kosmopoulos JC et al. ViWrap: A modular pipeline to identify, bin, classify, and predict viral–host relationships for viruses from metagenomes. iMeta 2023;2(3):e118. 10.1002/imt2.118.

44. Kieft K, Zhou Z, Anantharaman K. VIBRANT: automated recovery, annotation and curation of microbial viruses, and evaluation of viral community function from genomic sequences. Microbiome 2020;8(1):90. 10.1186/s40168-020-00867-0.

45. Ren J, Song K, Deng C et al. Identifying viruses from metagenomic data using deep learning. Quantitative Biology 2020;8(1):64–77. 10.1007/s40484-019-0187-4.

46. Guo J, Bolduc B, Zayed AA et al. VirSorter2: a multi-classifier, expert-guided approach to detect diverse DNA and RNA viruses. Microbiome 2021;9(1):37. 10.1186/s40168-020-00990-y.

47. Roux S, Adriaenssens EM, Dutilh BE et al. Minimum Information about an Uncultivated Virus Genome (MIUViG). Nat Biotechnol 2019;37(1):29–37. 10.1038/nbt.4306.

48. Nayfach S, Camargo AP, Schulz F et al. CheckV assesses the quality and completeness of metagenome-assembled viral genomes. Nat Biotechnol 2021;39(5):578–85. 10.1038/s41587-020-00774-7.

49. Camargo AP, Roux S, Schulz F et al. Identification of mobile genetic elements with geNomad. Nat Biotechnol 2024;42(8):1303–12. 10.1038/s41587-023-01953-y.

50. Bolduc B, Zablocki O, Turner D et al. Machine learning enables scalable and systematic hierarchical virus taxonomy. Nat Biotechnol published online 19 Dec. 2025. 10.1038/s41587-025-02946-9.

51. Langmead B, Salzberg SL. Fast gapped-read alignment with Bowtie 2. Nat Methods 2012;9(4):357–9. 10.1038/nmeth.1923.

52. Gregory AC, Gerhardt K, Zhong ZP et al. MetaPop: a pipeline for macro- and microdiversity analyses and visualization of microbial and viral metagenome-derived populations. Microbiome 2022;10(1):49. 10.1186/s40168-022-01231-0.

53. Paradis E, Schliep K. ape 5.0: an environment for modern phylogenetics and evolutionary analyses in R. Bioinformatics 2019;35(3):526–8. 10.1093/bioinformatics/bty633.

54. Oksanen J, Simpson GL, Blanchet FG et al. Vegan: Community Ecology Package, version 2.7-3. 4 Mar. 2026. https://cran.r-project.org/web/packages/vegan/index.html (19 Mar. 2026, date last accessed).

55. Wickham H, Chang W, Henry L et al. Ggplot2: Create Elegant Data Visualisations Using the Grammar of Graphics, version 4.0.3. 22 Apr. 2026. https://cran.r-project.org/web/packages/ggplot2/index.html (27 Aug. 2026, date last accessed).

56. Jones P, Binns D, Chang HY et al. InterProScan 5: genome-scale protein function classification. Bioinformatics 2014;30(9):1236–40. 10.1093/bioinformatics/btu031.

57. Shaffer M, Borton MA, McGivern BB et al. DRAM for distilling microbial metabolism to automate the curation of microbiome function. Nucleic Acids Research 2020;48(16):8883–900. 10.1093/nar/gkaa621.

58. Tesson F, Hervé A, Mordret E et al. Systematic and quantitative view of the antiviral arsenal of prokaryotes. Nat Commun 2022;13(1):2561. 10.1038/s41467-022-30269-9.

59. Yan Y, Zheng J, Zhang X et al. dbAPIS: a database of anti-prokaryotic immune system genes. Nucleic Acids Research 2024;52(D1):D419–25. 10.1093/nar/gkad932.

60. Roux S, Camargo AP, Coutinho FH et al. iPHoP: An integrated machine learning framework to maximize host prediction for metagenome-derived viruses of archaea and bacteria. PLOS Biology 2023;21(4):e3002083. 10.1371/journal.pbio.3002083.

61. Gruber-Vodicka HR, Seah BKB, Pruesse E. phyloFlash: Rapid Small-Subunit rRNA Profiling and Targeted Assembly from Metagenomes. mSystems 2020;5(5):e00920–20. 10.1128/mSystems.00920-20.

62. Chaumeil PA, Mussig AJ, Hugenholtz P et al. GTDB-Tk v2: memory friendly classification with the genome taxonomy database. Bioinformatics 2022;38(23):5315–6. 10.1093/bioinformatics/btac672.

63. Minh BQ, Schmidt HA, Chernomor O et al. IQ-TREE 2: New Models and Efficient Methods for Phylogenetic Inference in the Genomic Era. Mol Biol Evol 2020;37(5):1530–4. 10.1093/molbev/msaa015.

64. Chklovski A, Parks DH, Woodcroft BJ et al. CheckM2: a rapid, scalable and accurate tool for assessing microbial genome quality using machine learning. Nat Methods 2023;20(8):1203–12. 10.1038/s41592-023-01940-w.

65. Eren AM, Kiefl E, Shaiber A et al. Community-led, integrated, reproducible multi-omics with anvi’o. Nat Microbiol 2021;6(1):3–6. 10.1038/s41564-020-00834-3.

66. Kiefl E, Esen OC, Miller SE et al. Structure-informed microbial population genetics elucidate selective pressures that shape protein evolution. Science Advances 2023;9(8):eabq4632. 10.1126/sciadv.abq4632.

67. Kogay R, Neely TB, Birnbaum DP et al. Machine-Learning Classification Suggests That Many Alphaproteobacterial Prophages May Instead Be Gene Transfer Agents. Genome Biol Evol 2019;11(10):2941–53. 10.1093/gbe/evz206.

68. Gilchrist CLM, Chooi YH. clinker & clustermap.js: automatic generation of gene cluster comparison figures. Bioinformatics 2021;37(16):2473–5. 10.1093/bioinformatics/btab007.

69. Kogay R, Koppenhöfer S, Beatty JT et al. Formal recognition and classification of gene transfer agents as viriforms. Virus Evol 2022;8(2):veac100. 10.1093/ve/veac100.

70. Katoh K, Standley DM. MAFFT Multiple Sequence Alignment Software Version 7: Improvements in Performance and Usability. Mol Biol Evol 2013;30(4):772–80. 10.1093/molbev/mst010.

71. Steenwyk JL, Buida TJ III, Li Y et al. ClipKIT: A multiple sequence alignment trimming software for accurate phylogenomic inference. PLOS Biology 2020;18(12):e3001007. 10.1371/journal.pbio.3001007.

72. Kalyaanamoorthy S, Minh BQ, Wong TKF et al. ModelFinder: fast model selection for accurate phylogenetic estimates. Nat Methods 2017;14(6):587–9. 10.1038/nmeth.4285.

73. Bertelli C, Laird MR, Williams KP et al. IslandViewer 4: expanded prediction of genomic islands for larger-scale datasets. Nucleic Acids Res 2017;45(W1):W30–5. 10.1093/nar/gkx343.

74. Néron B, Denise R, Coluzzi C et al. MacSyFinder v2: Improved modelling and search engine to identify molecular systems in genomes. Peer Community Journal 2023;3:e28. 10.24072/pcjournal.250.

75. Wang M, Liu G, Liu M et al. ICEberg 3.0: functional categorization and analysis of the integrative and conjugative elements in bacteria. Nucleic Acids Res 2024;52(D1):D732–7. 10.1093/nar/gkad935.

76. Xie Z, Tang H. ISEScan: automated identification of insertion sequence elements in prokaryotic genomes. Bioinformatics 2017;33(21):3340–7. 10.1093/bioinformatics/btx433.

77. Néron B, Littner E, Haudiquet M et al. IntegronFinder 2.0: Identification and Analysis of Integrons across Bacteria, with a Focus on Antibiotic Resistance in Klebsiella. Microorganisms 2022;10(4):700. 10.3390/microorganisms10040700.

78. Chen S. fastp 1.0: An ultra-fast all-round tool for FASTQ data quality control and preprocessing. iMeta 2025;4(5):e70078. 10.1002/imt2.70078.

79. Kopylova E, Noé L, Touzet H. SortMeRNA: fast and accurate filtering of ribosomal RNAs in metatranscriptomic data. Bioinformatics 2012;28(24):3211–7. 10.1093/bioinformatics/bts611.

80. Patro R, Duggal G, Love MI et al. Salmon provides fast and bias-aware quantification of transcript expression. Nat Methods 2017;14(4):417–9. 10.1038/nmeth.4197.

81. Guerin E, Shkoporov A, Stockdale SR et al. Biology and Taxonomy of crAss-like Bacteriophages, the Most Abundant Virus in the Human Gut. Cell Host & Microbe 2018;24(5):653–664.e6. 10.1016/j.chom.2018.10.002.

82. Piedade GJ, Schön ME, Lood C et al. Seasonal dynamics and diversity of Antarctic marine viruses reveal a novel viral seascape. Nat Commun 2024;15(1):9192. 10.1038/s41467-024-53317-y.

83. Schulz F, Roux S, Paez-Espino D et al. Giant virus diversity and host interactions through global metagenomics. Nature 2020;578(7795):432–6. 10.1038/s41586-020-1957-x.

84. Nascimento-Silva G, Hardoim CCP, Custódio MR. The Porifera microeukaryome: Addressing the neglected associations between sponges and protists. Microbiological Research 2022;265:127210. 10.1016/j.micres.2022.127210.

85. Zhou K, Zhang T, Chen XW et al. Viruses in Marine Invertebrate Holobionts: Complex Interactions Between Phages and Bacterial Symbionts. Annu Rev Mar Sci 2024;16(1):467–85. 10.1146/annurev-marine-021623-093133.

86. Gregory AC, Zayed AA, Conceição-Neto N et al. Marine DNA Viral Macro- and Microdiversity from Pole to Pole. Cell 2019;177(5):1109–1123.e14. 10.1016/j.cell.2019.03.040.

87. Martin C, Emerson JB, Roux S et al. A call for caution in the biological interpretation of viral auxiliary metabolic genes. Nat Microbiol 2025;10(9):2122–9. 10.1038/s41564-025-02095-4.

88. Tal N, Millman A, Stokar-Avihail A et al. Bacteria deplete deoxynucleotides to defend against bacteriophage infection. Nat Microbiol 2022;7(8):1200–9. 10.1038/s41564-022-01158-0.

89. Bondy-Denomy J, Qian J, Westra ER et al. Prophages mediate defense against phage infection through diverse mechanisms. ISME J 2016;10(12):2854–66. 10.1038/ismej.2016.79.

90. Lin Z, Ruan C, Xia R et al. Bacterium–Phage Interactions Enhance Biofilm Resilience during Membrane Filtration Biofouling under Oxidative and Hydraulic Stresses. Environ Sci Technol 2025;59(17):8614–28. 10.1021/acs.est.5c00490.

91. Sun TW, Ku C. Unraveling gene content variation across eukaryotic giant viruses based on network analyses and host associations. Virus Evol 2021;7(2):veab081. 10.1093/ve/veab081.

92. Murtazalieva K, Mu A, Petrovskaya A et al. The growing repertoire of phage anti-defence systems. Trends in Microbiology 2024;32(12):1212–28. 10.1016/j.tim.2024.05.005.

93. Namirimu T, Park MJ, Yang SH et al. Parashewanella tropica sp. nov., a mesophilic bacterium isolated from a marine sponge from Chuuk lagoon, Federated States of Micronesia, and emended description of the genus Parashewanella. International Journal of Systematic and Evolutionary Microbiology 2019;69(10):3256–61. 10.1099/ijsem.0.003617.

94. Yoon BJ, You HS, Lee DH et al. Aquimarina spongiae sp. nov., isolated from marine sponge Halichondria oshoro. International Journal of Systematic and Evolutionary Microbiology 2011;61(2):417–21. 10.1099/ijs.0.022046-0.

95. Vasu K, Nagaraja V. Diverse Functions of Restriction-Modification Systems in Addition to Cellular Defense. Microbiology and Molecular Biology Reviews 2013;77(1):53–72. 10.1128/mmbr.00044-12.

96. Wu Z, Chen G, He L et al. Structural Insights into the Regulatory Mechanisms of the Toxic Activity of Sofic in Anti-Phage Defense Systems. International Journal of Molecular Sciences 2025;26(13):6074. 10.3390/ijms26136074.

97. Barrangou R, Marraffini LA. CRISPR-Cas Systems: Prokaryotes Upgrade to Adaptive Immunity. Molecular Cell 2014;54(2):234–44. 10.1016/j.molcel.2014.03.011.

98. Dy RL, Przybilski R, Semeijn K et al. A widespread bacteriophage abortive infection system functions through a Type IV toxin–antitoxin mechanism. Nucleic Acids Research 2014;42(7):4590–605. 10.1093/nar/gkt1419.

99. Jain C, Rodriguez-R LM, Phillippy AM et al. High throughput ANI analysis of 90K prokaryotic genomes reveals clear species boundaries. Nat Commun 2018;9(1):5114. 10.1038/s41467-018-07641-9.

100. LeRoux M, Srikant S, Teodoro GIC et al. The DarTG toxin-antitoxin system provides phage defence by ADP-ribosylating viral DNA. Nat Microbiol 2022;7(7):1028–40. 10.1038/s41564-022-01153-5.

101. Bobonis J, Mitosch K, Mateus A et al. Bacterial retrons encode phage-defending tripartite toxin– antitoxin systems. Nature 2022;609(7925):144–50. 10.1038/s41586-022-05091-4.

102. Zhang T, Tamman H, Coppieters ’t Wallant K et al. Direct activation of a bacterial innate immune system by a viral capsid protein. Nature 2022;612(7938):132–40. 10.1038/s41586-022-05444-z.

103. Cohen D, Melamed S, Millman A et al. Cyclic GMP–AMP signalling protects bacteria against viral infection. Nature 2019;574(7780):691–5. 10.1038/s41586-019-1605-5.

104. Ofir G, Herbst E, Baroz M et al. Antiviral activity of bacterial TIR domains via immune signalling molecules. Nature 2021;600(7887):116–20. 10.1038/s41586-021-04098-7.

105. Beamud B, Benz F, Bikard D. Going viral: The role of mobile genetic elements in bacterial immunity. Cell Host & Microbe 2024;32(6):804–19. 10.1016/j.chom.2024.05.017.

106. Midonet C, Barre FX. Xer Site-Specific Recombination: Promoting Vertical and Horizontal Transmission of Genetic Information. Microbiol Spectr 2014;2(6):2.6.29. 10.1128/microbiolspec.MDNA3-0056-2014.

107. Shakya M, Soucy SM, Zhaxybayeva O. Insights into origin and evolution of α-proteobacterial gene transfer agents. Virus Evol 2017;3(2):vex036. 10.1093/ve/vex036.

108. Craske MW, Wilson JS, Fogg PCM. Gene transfer agents: structural and functional properties of domesticated viruses. Trends in Microbiology 2024;32(12):1200–11. 10.1016/j.tim.2024.05.002.

109. Biers EJ, Wang K, Pennington C et al. Occurrence and Expression of Gene Transfer Agent Genes in Marine Bacterioplankton. Applied and Environmental Microbiology 2008;74(10):2933–9. 10.1128/AEM.02129-07.

110. Lang AS, Beatty JT. Genetic analysis of a bacterial genetic exchange element: The gene transfer agent of *Rhodobacter capsulatus*. Proc Natl Acad Sci USA 2000;97(2):859–64. 10.1073/pnas.97.2.859.

111. Sherlock D, Leong JX, Fogg PCM. Identification of the First Gene Transfer Agent (GTA) Small Terminase in *Rhodobacter capsulatus* and Its Role in GTA Production and Packaging of DNA. J Virol 2019;93(23):e01328–19. 10.1128/JVI.01328-19.

112. Bárdy P, Füzik T, Hrebík D et al. Structure and mechanism of DNA delivery of a gene transfer agent. Nat Commun 2020;11(1):3034. 10.1038/s41467-020-16669-9.

113. McDaniel LD, Young EC, Ritchie KB et al. Environmental Factors Influencing Gene Transfer Agent (GTA) Mediated Transduction in the Subtropical Ocean. PLOS ONE 2012;7(8):e43506. 10.1371/journal.pone.0043506.

